# The goblet cell intrinsic circadian clock drives temporal control of mucin dynamics and barrier function

**DOI:** 10.64898/2026.12.02.770445

**Authors:** Laura Campbell, Charles Gyasi, Michal Dudek, Omer Aziz, Bart N. Lambrecht, Lars Vereecke, Qing-Jun Meng, Richard K. Grencis, David J. Thornton

## Abstract

The circadian clock is a cell-intrinsic circadian timing mechanism that controls rhythmic outputs of gene expression and protein activity, allowing an organism to anticipate and respond to daily rhythmic changes in their environment. The intestinal mucus barrier provides frontline protection to the epithelium and controls daily access of particulates, microbes, and toxins to the underlying mucosal tissues. Goblet cells are specialised epithelial cells that instruct and maintain the protective mucus barrier through the highly dynamic production of gel-forming mucins. It remains largely unknown whether goblet cell functions are regulated by circadian rhythms and if goblet cells contain intrinsic circadian clocks. Here, we show that intestinal mucus-associated properties change over a diurnal 24-hour cycle in mice, including the apparent number of goblet cells per crypt and mucin glycosylation patterns. We also demonstrate that intestinal goblet cells express key components of the molecular clock. Crucially, time resolved RNAseq in sorted primary colonic goblet cells revealed daily expression patterns of more than 1,400 genes, including genes involved in mucin glycosylation and cholesterol biosynthesis. Goblet cell-specific deletion of the core clock factor *Bmal1* resulted in disruption of the colonic mucus barrier and loss of diurnal regulation of goblet cell dynamics, and both the luminal localisation and diversity of gut microbiota, demonstrating a critical role for a key circadian clock factor BMAL1 in goblet cells in regulating the epithelial barrier. Together, these findings identify intrinsic circadian clocks in goblet cells as critical temporal regulators of intestinal barrier, maintenance revealing a previously under-appreciated link between daily rhythms and mucus layer homeostasis in the gut.

## Introduction

The colonic epithelium forms a critical barrier at the interface between host tissues and the dense microbial community of the gut lumen. This barrier is reinforced by a mucus layer that serves as the first line of defence, limiting direct microbial contact while permitting controlled host–microbe interactions. The mucus barrier is subject to diurnal challenges associated with feeding and rest/activity cycles, but little is known about temporal changes in the barrier across the 24-hour day. Mucus in the colon is predominantly composed of the gel-forming mucin MUC2, a heavily O-glycosylated polymer that confers both structural integrity and selective permeability to the barrier [1, 2]. The colonic mucus is organized into a bilayer consisting of a dense inner layer that is largely impermeable to bacteria and a looser outer layer that provides a niche for commensal microbes. Disruption of this architecture permits bacterial penetration and has been strongly linked to intestinal inflammation and disease [3, 4].

Goblet cells are the principal mediators of the mucus barrier, responsible for the synthesis, storage, and secretion of MUC2. These specialised epithelial cells produce mucins through a tightly regulated secretory pathway, involving extensive post-translational modification and packaging into apical granules prior to exocytosis [3]. Upon secretion, mucins rapidly expand to form the hydrated mucus gel network, establishing the physical scaffold of the barrier. Goblet cells are functionally heterogeneous and spatially organized along the crypt–surface axis, contributing to distinct mucus properties and defence mechanisms across the epithelium [5]. In addition, goblet cells actively respond to microbial, immune, and neuronal cues, enabling dynamic modulation of mucus production in response to daily environmental changes. Perturbation of goblet cell function or mucin production leads to compromised barrier integrity and is a hallmark of gastrointestinal pathologies, including inflammatory bowel disease [6].

The mucus layer is not static but undergoes continuous renewal, driven by goblet cell secretion. In the distal colon, the inner mucus layer is replenished within hours, reflecting a highly dynamic system that must maintain barrier integrity under constant microbial and mechanical challenge [7]. Despite this rapid turnover, the potential for daily temporal regulation of goblet cell activity and mucus production has only recently been considered.

Circadian rhythms are endogenous, approximately 24-hour oscillations that coordinate physiological processes across tissues to align with the environmental light/dark cycle. These rhythms are generated by transcriptional–translational feedback loops involving core clock genes, including *BMAL1*, *CLOCK*, *PER*, and *CRY*, and are present not only in the central nervous system but also in peripheral tissues such as the intestine [7]. In the gastrointestinal tract, circadian regulation has been shown to influence epithelial proliferation, immune responses, and barrier integrity, with disruption of these rhythms linked to increased susceptibility to inflammatory disease [8-10]. Notably, intestinal epithelial cells exhibit intrinsic circadian clocks, and loss of core clock components such as BMAL1 disrupts rhythmic cellular processes and compromises barrier function [11]. However, it remains to be shown whether goblet cells have an intrinsic circadian clock and, if so, the extent to which these clocks regulate goblet cell functions.

Given the central role of goblet cells in the intestinal barrier and the dynamic nature of mucus secretion, we hypothesized that goblet cell function is temporally regulated by circadian mechanisms. To address this, we first examined goblet cell and mucus properties in wild-type mice and identified a diurnal pattern in goblet cell numbers and mucin dynamics within the colonic epithelium. To gain mechanistic insight into the circadian regulation of goblet cell functions, we utilised a Ros26YFP-Muc2iCre [12] (Muc2-iCre:YFP) reporter mouse model to isolate colonic goblet cells at 4-hour intervals over a 24-hour period and performed transcriptomic profiling, revealing time-of-day-dependent gene expression programs associated with mucin glycosylation and cholesterol biosynthesis. Finally, to directly test the role of the intrinsic clock in goblet cells, we generated a goblet cell-specific *Bmal1* knockout model. Deletion of *Bmal1* in Muc2-expressing cells resulted in loss of circadian regulation of goblet cell dynamics, disruption of mucus barrier and loss of diurnal localisation and diversity of microbiota. These findings demonstrate a critical role for the circadian clock in regulating epithelial barrier integrity at the level of a single secretory lineage – the goblet cell.

## Results

### Goblet cell abundance, mucin production, and mucus barrier integrity exhibit diurnal variation

To investigate whether goblet cell mucin content (here referred to as goblet cell size), number and distribution vary across the circadian cycle, we analysed colonic tissue from wild-type (WT) C57Bl/6J mice collected at multiple Zeitgeber times over 24 hours. Periodic acid–Schiff (PAS) staining revealed time-of-day-dependent differences in epithelial morphology, with changes in goblet cell distribution and crypt architecture (Fig. 1A). Quantitative analysis demonstrated significant variation in crypt length, with increased crypt length observed during the active phase (∼33% increase from ZT3 to ZT15 and ZT19) (Fig. 1B). The number of PAS-positive goblet cells displayed similar diurnal variation, peaking during the active phase (∼58% increase from ZT3 to ZT19), while goblet cell size remained relatively unchanged (Fig. 1B).

**Figure 1.**
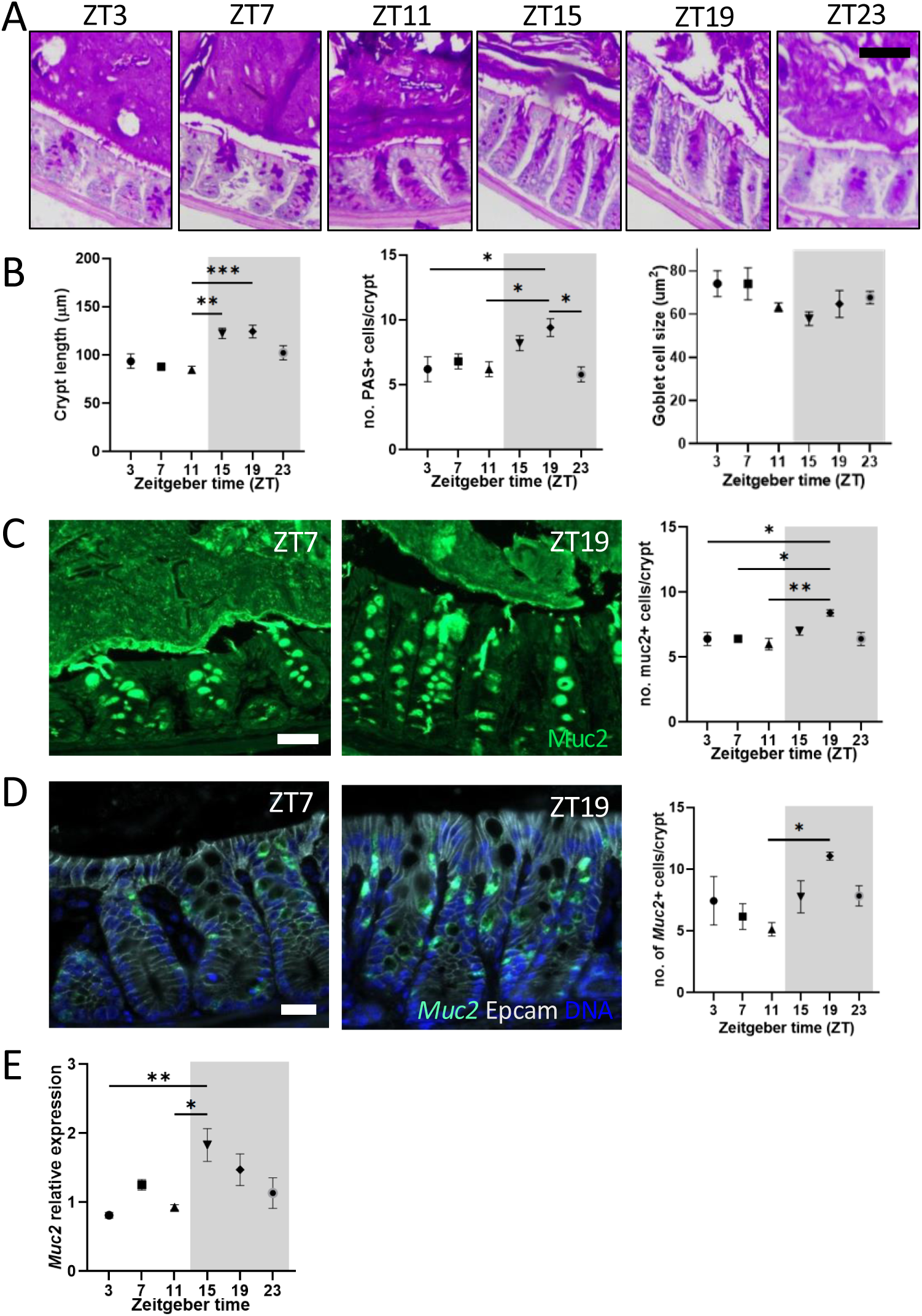
Diurnal fluctuations in distal colon goblet cell mucin production. C57BL/6 mice were kept under 12 h/12 h light/dark cycles (ZT = zeitgeber time, ZT0 = lights-on; ZT12 = lights-off) and distal colon tissues collected every 4 h over 24 h. (A) Representative PAS staining of colon tissue sections over 24 h. (B) Quantification of PAS staining over 24 h showing crypt length, number of goblet cells/crypt and goblet cell size (defined as the mucin-stained area of the cell). PAS-stained representative sections of five mice/group were analysed. (C) Representative Muc2 glycoprotein staining and quantification over 24 h from distal colon sections. (D) Representative images of RNAscope-stained colon sections, *Muc2* transcript (in green) with anti-Epcam co-staining (grey). Quantification performed on stained sections for *Muc2*+ cells per crypt. (E) Relative expression of *Muc2* transcript collected from whole colon tissue collected over 24 h. Data are representative of two independent experiments (bars, 100µm).. Error bars indicate the mean ± SEM. Comparisons between groups were calculated using a one-way ANOVA. *, p ≤ 0.05; **, p ≤ 0.01; ***P ≤ 0.001.

To specifically assess Muc2-mucin-producing colonic goblet cells, we quantified Muc2-positive cells by immunofluorescence staining for Muc2 glycoprotein and RNA *in situ* hybridisation (RNAscope) for *Muc2* transcript. Both analyses revealed increased numbers of Muc2-producing goblet cells during the active phase, peaking at ZT19 (Fig. 1C,D). Consistent with these cellular changes, quantitative RT-PCR of whole colonic tissue demonstrated changes in *Muc2* transcript levels, with elevated expression during the active phase (Fig. 1E). Together, these findings demonstrate that mucin production by goblet cells is under diurnal regulation.

Given these temporal changes within goblet cells, we next examined whether mucus barrier properties were similarly diurnally regulated. Analysis of the inner mucus layer within the colon revealed a marked reduction in thickness during the active phase (ZT19 and ZT23), especially towards the end of the activity phase, despite the apparent increased abundance of Muc2-containing goblet cells (Fig. S1A). Fluorescence *in situ* hybridisation (FISH) using a global 16S bacterial probe demonstrated that this reduction in barrier thickness was associated with increased proximity of luminal bacteria to the epithelial surface (Fig. S1A). Consistent with these observations, lectin staining using UEA1 (fucose-binding lectin) further indicated reduced barrier thickness at nighttime points when mice are active (Fig. S1B). These data reveal an under-appreciated dynamic change of the mucus barrier between resting and active periods.

### Glycosylation of mucins is dynamically regulated across the circadian cycle

To determine whether there are daily changes in Muc2 mucin glycosylation, we assessed glycosylation patterns using lectin staining. Staining with wheat germ agglutinin (WGA), which binds to N-acetylglucosamine and sialic acid residues, showed no variation across time (Fig. 2A), indicating these glycan signatures remain stable.

**Figure 2.**
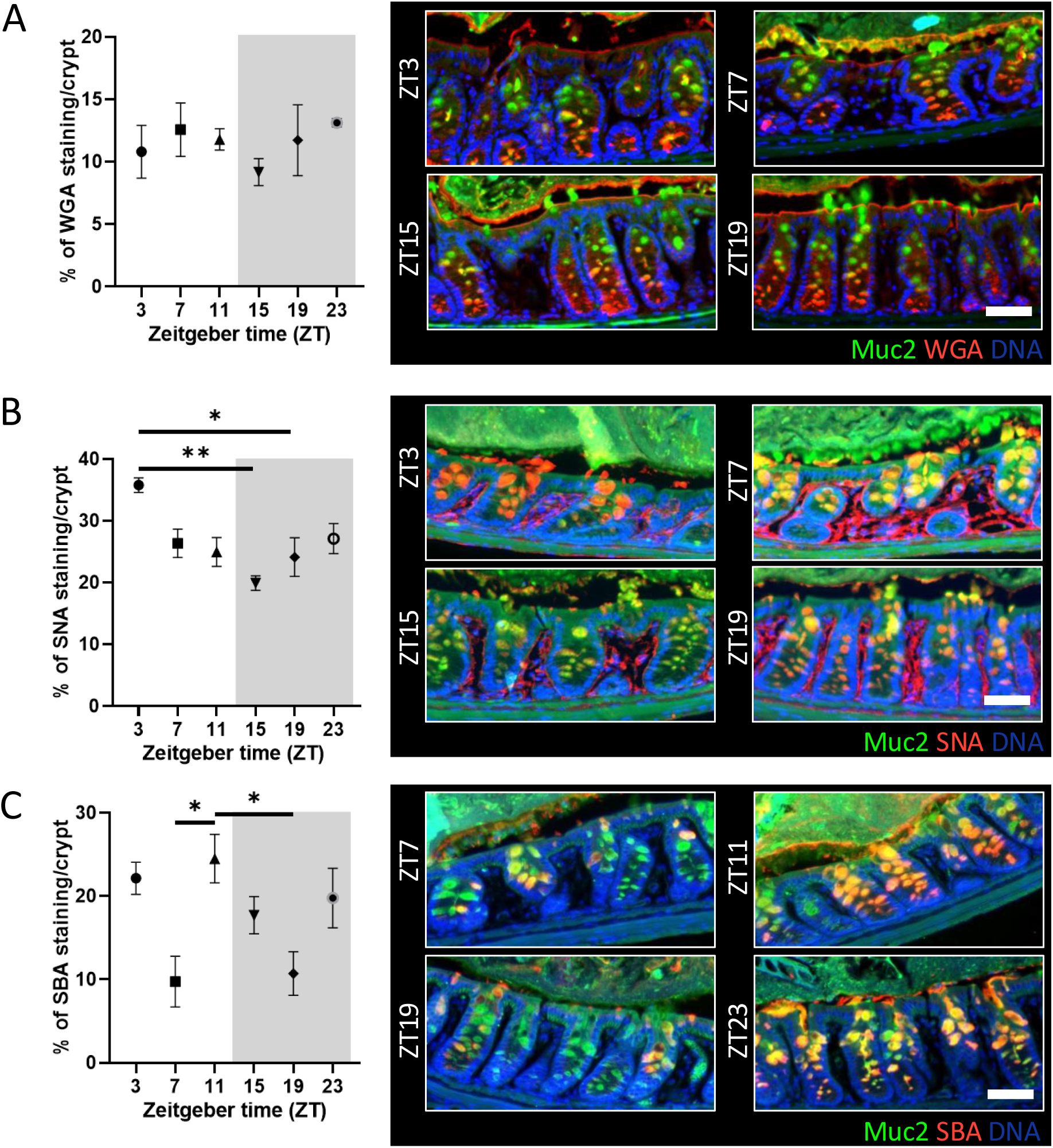
Diurnal variation in goblet cell mucin glycosylation. Distal colon sections were collected from C57BL/6 mice over 24 h and methacarn fixed sections were co-stained for Muc2 and a panel of lectins. Representative colon sections from C57BL/6 mice stained for Muc2 and lectins WGA; GlcNAc (A) SNA; Neu5Ac (B) and SBA; GalNAc (C) (bar, 50µm). Percentage number of lectin positive cells/crypt was determined over 24 h from distal colon sections (n = 5 mice/group). Error bars indicate the mean ± SEM. Comparisons between groups were calculated using a one-way ANOVA. *, p ≤ 0.05; **, p ≤ 0.01; (ZT = zeitgeber time, ZT0 = lights-on; ZT12 = lights-off).

In contrast, other glycan structures displayed marked temporal regulation. Sambucus nigra agglutinin (SNA), which detects α2,6-linked sialic acid residues, showed a diurnal pattern with significant reduction during the active phase (Fig. 2B), consistent with altered sialylation of mucins at later time points. Soybean agglutinin (SBA), which binds N-acetylgalactosamine-containing glycans, fluctuated with lower levels in the middle of the day and middle of the night (Fig. 2C). These findings demonstrate that some glycosylation pathways are temporally regulated.

### Colonic goblet cells express intrinsic circadian clock components

Given the dynamic changes observed in goblet cell Muc2 production and glycosylation, we next investigated whether goblet cells themselves possess circadian clock components.

Immunofluorescence analysis demonstrated co-localisation of the core clock proteins BMAL1 (representing the positive arm of the clock) and PER1 (representing the negative arm of the clock) within Muc2-positive goblet cells in the murine colon (Fig. 3A), providing direct evidence of clock protein expression within goblet cells. To confirm these findings at the transcriptional level, RNA *in situ* hybridisation (RNAscope) revealed the presence of *Per1* and *Bmal1* transcripts within goblet cells (Fig. 3B,C). These results indicate that goblet cells actively express key canonical clock components.

**Figure 3.**
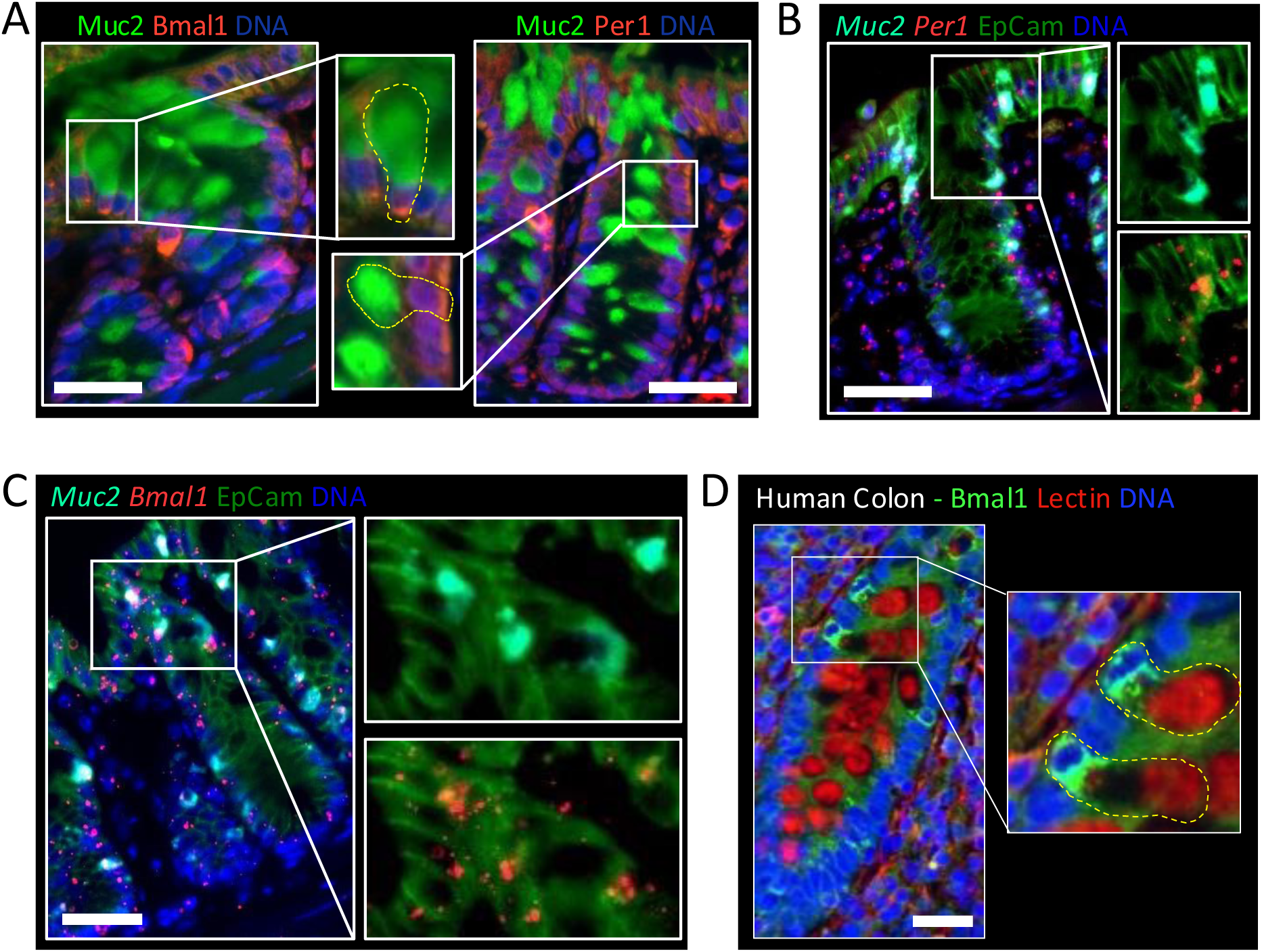
Colonic goblet cells express components of the core circadian clock. (A) Distal colon sections were collected from C57BL/6 mice and co-stained for Muc2 glycoprotein (green) and either Bmal1 or Per1 (red) by immunofluorescence. Images demonstrate localization of Muc2 in goblet cell secretory vesicles and Bmal1/Per1 expression within the same cells (bar, 25µm). (B and C) RNAscope-stained colon sections of *Muc2* (light blue) and either *Per1* (B) or *Bmal1* (C) transcripts (red), co-stained with anti-EpCam antibody (epithelial marker -green) and DAPI (nuclear -blue). Staining reveals co-localisation of *Muc2* and *Per1* or *Bmal1* within the nuclei of goblet cells (bar, 25µm,). (D) Human colon FFPE section stained for RCA Lectin (goblet cells – red) and BMAL1 protein (green) shows co-localisation (bar, 25µm).

Importantly, analysis of human colonic tissue demonstrated BMAL1 expression within lectin-positive goblet cells (Fig. 3D), indicating conservation across species. Moreover, expression of *Bmal1* and *Per1* mRNA was observed in goblet cells throughout the murine gastrointestinal tract, including the small intestine, caecum, and colon (Fig. S2 A,B,C), demonstrating that goblet cell–intrinsic circadian clocks represent a conserved feature of intestinal epithelium.

### Rhythmic transcriptome of colonic goblet cells

Next, time-series RNAseq analysis within a 24-hour cycle was used to gain mechanistic insights into the circadian regulation of goblet cell functions. To this end, primary goblet cells were isolated from the colons of Muc2iCre-YFP mice using FACS sorting at 6 different Zeitgeber time (ZT) points, 4 hours apart (Fig. 4A). Enrichment of goblet cells were validated by a cluster of YFP positive cells in the Muc2iCre mouse group but not in WT mice (Fig. S3A) and by the high expression of goblet cell-associated transcripts including *Muc2* and related secretory genes (Fig. S3B). Principal Component Analysis (PCA) of global gene expression (total genes 11,567) demonstrated a clear separation of samples by Zeitgeber time, supporting temporal variation in goblet cell transcriptome (Fig. S3C). In total, 1460 transcripts were identified as significantly rhythmic with a Benjamini-Hochberg adjusted p value (BH.Q) ≤0.05 (n=3 biological replicates per timepoint), including most core clock genes e.g., *Arntl* and *Per1* (Fig.4B-E). A Rose plot revealed a 24-hour pattern in the phase distribution of rhythmic transcripts, with the majority of genes peaking during the resting phases, in particular ZT10 before the onset of activity (Fig.4F).

**Figure 4.**
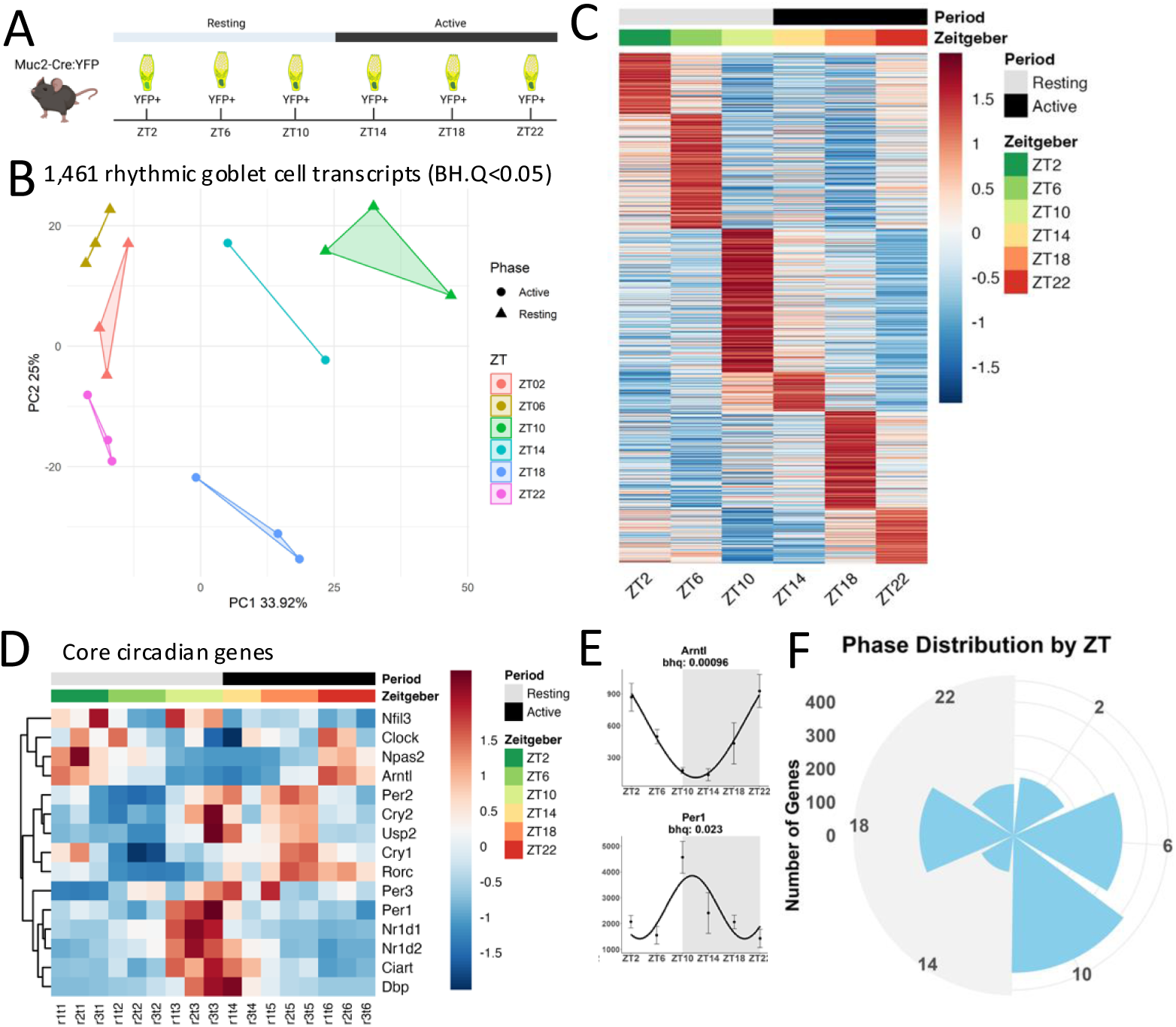
Goblet cells have a rhythmic transcriptome. (A) Schematic illustrating time-series collection of sorted goblet cells from Muc2-cre:YFP mice every 4 h for 24 h for bulk RNA sequencing and transcriptomic analysis. (B) Principal Component Analysis (PCA) of the cycling transcriptome (1,460 rhythmic transcripts) showing variation within and between time-points. Time-points are differentiated by colour (ZT = zeitgeber time, ZT0 = lights-on; ZT12 = lights-off). (C) Heat map depicting the expression patterns of 1,460 rhythmic genes (RAIN BH.Q<0.05, n=3 biological replicates per timepoint). Genes were clustered according to timing of peak expression. Red is upregulated and blue is downregulated based on Zscores. (D) Heat map of core circadian genes illustrating robust oscillatory expression of circadian genes. (E) Representative expression profiles showing normalized mRNA abundance of positive (*Bmal1*) and negative (*Per1*) regulators of the circadian clock. White bars represent inactivity and grey bars represent activity. (F) Rose plot depicting the phase distribution of rhythmic transcripts, with the main peak of gene expression detected at ZT10.

KEGG pathway enrichment analysis of rhythmically expressed genes highlighted significant enrichment of metabolic and cellular pathways across the circadian cycle, including cholesterol biosynthesis which peaked at ZT10 (2 hours before activity phase) and mucin-related processes (mucin O-glycan biosynthesis peaked at ZT2, while N-glycan biosynthesis peaked at ZT6) (Fig. 5A-C). Among the mucin related genes, 9 glycosyltransferase genes showed significant rhythmic expression with distinct phase, including *Galnt1, Galnt4, Galnt7, Galnt10, Galnt12, B3gnt6, B3gnt7, Fut9* (Fig. 5D,E). Of note, pathway-level analysis revealed that the circadian regulation is not uniformly distributed across goblet cell functions, with other pathways including lipid metabolism, cell differentiation, and immune response were not enriched in the rhythmic transcriptome under the thresholds set in the analysis (Fig. S4).

**Figure 5.**
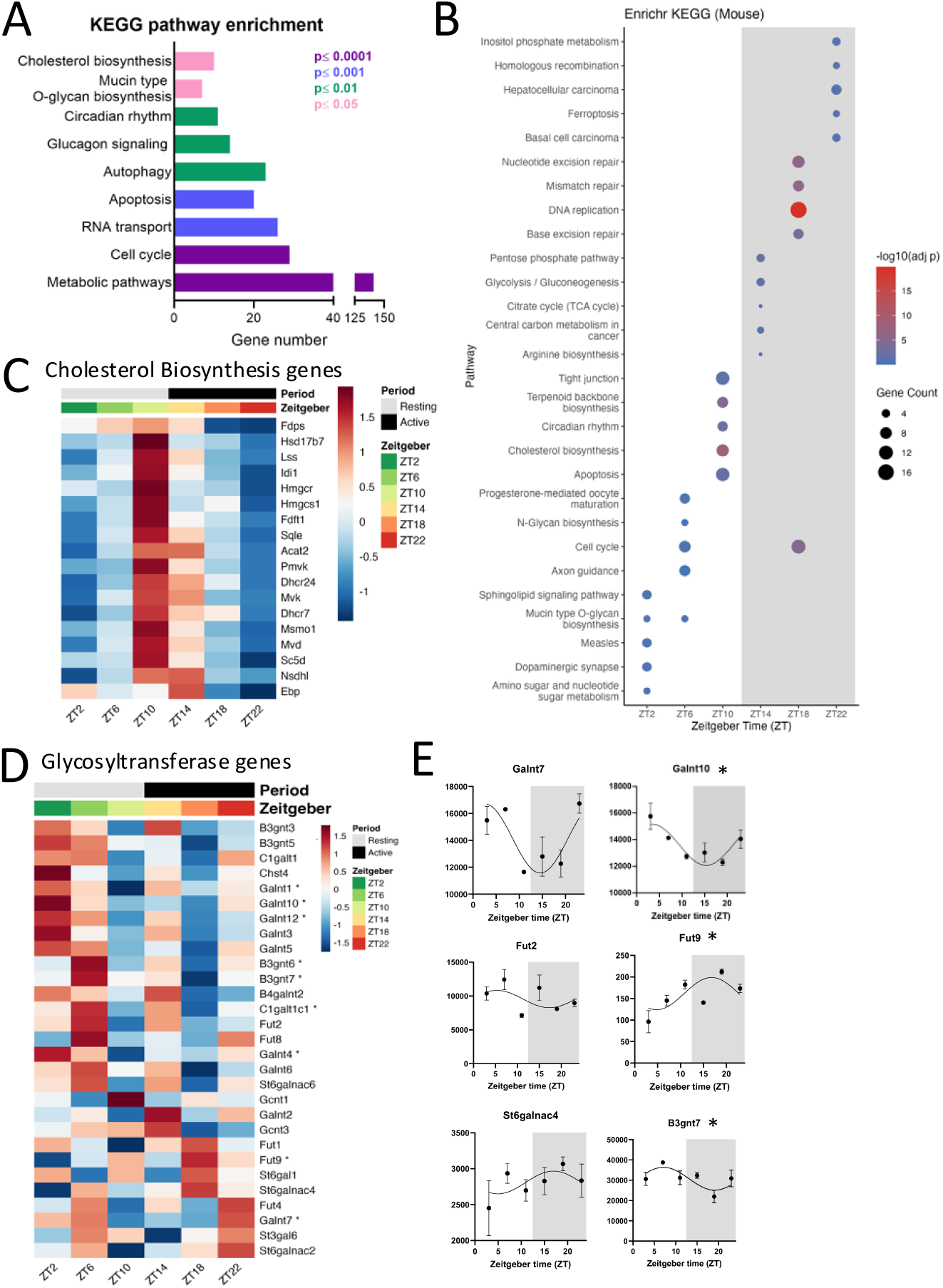
Circadian regulation of metabolic and glycosylation pathways in colonic goblet cells. (A) KEGG pathway enrichment analysis of rhythmically expressed genes highlights significant enrichment of metabolic and cellular pathways, including cholesterol biosynthesis and mucin-related processes. Significance values are colour coded to bars. (B) Enrichr KEGG pathway analysis of rhythmic genes grouped by peak expression at each Zeitgeber time reveals distinct temporal enrichment of biological pathways across the circadian cycle. White bars represent inactive and grey bars represent active. (C) Heat map of cholesterol biosynthesis pathway genes demonstrates coordinated rhythmic expression, with most genes peaking at ZT10. (D) Heat map of selected glycosyltransferase genes shows distinct clusters of temporal expression patterns. *-represents significantly rhythmic genes. Red is upregulated and blue is downregulated based on Z-scores. (E) Representative expression profiles showing normalized mRNA abundance of glycosyltransferase genes which illustrate diverse rhythmic patterns, with distinct phase relationships across the circadian cycle.

### Loss of the core clock gene *Bmal1* in goblet cells dysregulated mucus barrier properties and the gut microbiota

To directly test the role of the intrinsic molecular clock in goblet cells, we generated a conditional goblet cell-specific *Bmal1* knockout mouse model by crossing the novel Muc2-iCre:YFP mouse with the floxed *Bmal1* mouse. *Bmal1* is an indispensable component of the molecular clock. The resulting Muc2-iCre:*Bmal1*fl/fl mouse is referred to here as Muc2-*Bmal1* KO. Deletion of *Bmal1* in Muc2-expressing goblet cells resulted in a complete loss of time-of-day variation in the number of PAS+ goblet cells per crypt (FIG. 6A,B), daily Muc2 lectin staining patterns (FIG. S5), and markedly disrupted the daily changes in the thickness of the inner mucus layer (Fig. 6C). Together, these findings demonstrate a critical role for a key circadian clock factor BMAL1 expressed within goblet cells in regulating the daily dynamics of goblet cells and the mucus barrier.

**Figure 6.**
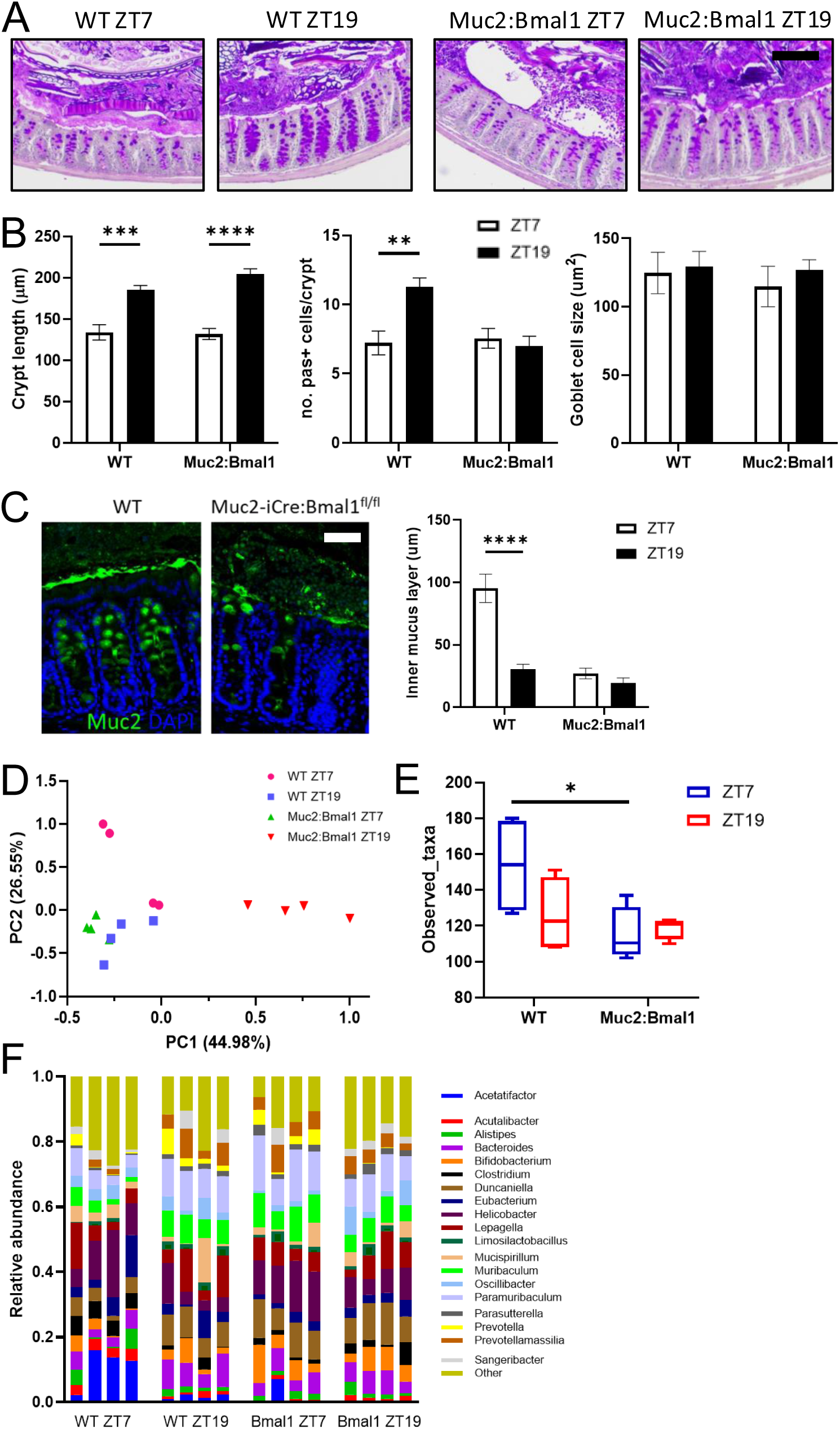
Goblet cell–intrinsic deletion of *Bmal1* alters mucus barrier properties and is associated with changes in the gut microbiota. (A) Representative PAS-stained sections of distal colon from wild-type (WT) and Muc2-Bmal1 KO mice collected at ZT7 and ZT19 (bar, 100µm). (B) Quantification of PAS-stained sections showing crypt length, number of PAS+ cells per crypt, and goblet cell size in WT and Muc2-Bmal1 KOmice at ZT7 and ZT19. (C) Representative immunofluorescent staining for Muc2 (green) with DAPI (blue) and corresponding quantification of inner mucus layer thickness (µm), demonstrating altered mucus barrier properties in Muc2-Bmal1 KO mice. (bar, 50µm). (D) Principal component analysis (PCA) of 16S rRNA gene sequencing data from stool samples collected from WT and Muc2-Bmal1 KO mice at ZT7 and ZT19 shows separation by genotype and time of day. (E) Observed taxa (alpha diversity) analysis reveals differences in microbial richness between WT and Muc2:Bmal1 KO mice across time points. (F) Relative abundance of bacterial genera in stool samples from WT and Muc2:Bmal1 mice at ZT7 and ZT19, demonstrating genotype- and time-dependent shifts in microbiota composition. Error bars indicate the mean ± SEM. Comparisons between groups were calculated using a two-way ANOVA. *, p ≤ 0.05; **, p ≤ 0.01; ***P ≤ 0.001; ****P ≤ 0.0001.

Diurnal rhythm in intestinal microbiota has been reported, and recent work has shown that ablation of Bmal1 in all intestinal epithelial cells disrupts the rhythmicity of the microbiota [11]. To define the contribution of the goblet cell intrinsic clock in this daily regulation, we assessed the diversity of bacterial taxa in the intestine between WT and Muc2-*Bmal1* KO mice. Principal component analysis (PCA) of 16S rRNA gene sequencing data from stool samples showed separation by genotype and time of day between WT and Muc2-*Bmal1* KO mice (Fig. 6D). Observed taxa (alpha diversity) analysis revealed differences in microbial richness (FIG. 6E) and abundance of bacterial genera (FIG. 6F) in stool samples from WT and Muc2-*Bmal1* KO mice at ZT7 and ZT19, demonstrating genotype- and time-dependent shifts in microbiota composition. Our data suggest that the goblet cell intrinsic clock is a major contributor to the diurnal changes in the diversity of intestinal bacterial taxa.

## Discussion

The intestinal mucosa is exposed to a continuously changing luminal environment, with predictable daily fluctuations in feeding, nutrient availability, microbial activity and epithelial function. Circadian clocks within the intestinal epithelium coordinate many of these processes, including epithelial proliferation, regeneration, metabolism, motility and immune function [8, 10, 13]. Despite these important biological insights of gut epithelial circadian rhythm, little was known about whether goblet cells, which are critical for the production and maintenance of the protective intestinal mucus barrier, contain intrinsic clocks, and if so, what these clocks regulate. Here, for the first time we show expression of clock genes and proteins in Muc2-expressing intestinal goblet cells and that specific disruption of intrinsic goblet cell clocks negatively impacts mucus barrier function.

Goblet cell abundance, Muc2 expression and crypt morphology all varied across the light-dark cycle, with the greatest number of Muc2-producing cells observed during the active phase. Surprisingly, however, this increase coincided with a reduction in the thickness of the inner mucus layer and closer bacterial proximity to the epithelium. At first glance these findings appear paradoxical, as increased goblet cell abundance would be expected to increase the thickness of the mucus barrier. Rather than reflecting reduced mucus production, we propose that these observations represent increased mucus flux or turnover during the active phase. Circadian clocks function to anticipate predictable environmental changes, and the onset of feeding in the active phase in nocturnal mice is associated with increased microbial metabolism and mechanical stress. Under these conditions, enhanced mucus synthesis and secretion coupled with accelerated mechanical shedding due to increased bowel movement and/or microbial degradation would generate a thinner but more rapidly renewed mucus layer [7, 14]. Such a model is consistent with previous work demonstrating that the colonic mucus barrier is continuously replenished and that mucus thickness reflects the balance between mucus secretion, its extracellular expansion and degradation rather than the absolute rate of mucin synthesis alone [15-18]. Given the relatively short 24-hour experimental window, it is unlikely that the observed changes in goblet cell abundance reflect complete turnover of the goblet cell population.. Instead, the temporal differences are more consistent with changes in intracellular mucin storage and secretion, whereby release of Muc2 from secretory granules reduces the intracellular mucin signal detected by PAS and Muc2 immunostaining. Together, these observations suggest that circadian regulation of goblet cells may coordinate not simply the number of mucus-producing cells, but the timing of mucin synthesis, storage and secretion with the physiological demands of the active phase.

A major challenge of analysing the cell intrinsic clock in goblet cells was that long-term culture of primary goblet cells has not been possible; therefore, we obtained a novel *in vivo* Muc2-YFP mouse model to study this *in situ*. This allowed FACS sorting of goblet cells at 4-hour intervals throughout a 24-hour cycle. To the best of our knowledge, this is the first time-of-day resolved transcriptome study of primary goblet cells isolated from mice. Given that most published goblet cell transcriptome studies [5, 19] rely on samples collected during the daytime—which corresponds to the resting phase of nocturnal mice—our dataset provides valuable insight into the daily functions of goblet cells, particularly during their active phase. Indeed, approximately 30% of rhythmic genes in our dataset peaked during the active phase, highlighting the extent of transcriptional information that could be missed by conventional single-time-point sampling. This time-resolved dataset therefore provides a framework for understanding how goblet-cell activity is temporally coordinated with the intestinal environment.

This genome-wide approach revealed 1,460 rhythmic transcripts which included all core clock genes. Pathway-level analysis of these genes identified significant enrichment of metabolic and cellular pathways across the circadian cycle. Some pathways including autophagy, mucin O-glycosylation and cholesterol biosynthesis are circadian regulated and directly relevant to mucin/mucus production. Autophagy, for example, has an important role in maintaining goblet-cell secretory capacity by alleviating endoplasmic reticulum stress and thereby supporting mucus secretion [20].

We observed temporal changes in some but not all lectin-binding patterns of Muc2-positive secretory granules in goblet cells, indicating that specific glycan structures are remodelled throughout the day while others remain remarkably stable. These observations were strongly supported by our goblet cell transcriptomic analysis, which identified rhythmic expression of multiple (but not all) glycosyltransferases involved in mucin O-glycan production together with significant enrichment of mucin O-glycan biosynthetic pathways [21]. Our findings suggest that circadian clocks influence both the quantity of mucins present in the mucus barrier and their biochemical characteristics. Because MUC2 O-glycans influence mucus organisation, susceptibility to degradation, microbial adhesion and nutrient availability, temporal remodelling of these glycans could provide a mechanism by which the host adapts mucus barrier properties to predictable fluctuations in the intestinal microbial environment [22]. Thus, the circadian regulation of goblet cells may extend beyond controlling mucus quantity to regulating mucus quality. Circadian clock regulation of mucin glycosylation may therefore represent an anticipatory mechanism by which the host shapes mucus barrier composition and function to accommodate predictable fluctuations in microbial activity across the day.

Another key finding was the strong circadian regulation of the cholesterol biosynthesis pathway within goblet cells. Cholesterol is an essential structural component of cellular membranes and plays fundamental roles in Golgi organisation, secretory granule biogenesis and regulated exocytosis [23]. We therefore speculate that rhythmic cholesterol synthesis supports the substantial membrane remodelling required for Muc2 biosynthesis and secretion [24, 25], while potentially influencing Golgi-dependent glycosylation of newly synthesised mucins [14, 26]. The observation that cholesterol biosynthesis peaks before the onset of the active phase is consistent with an anticipatory programme in which goblet cells prepare for increased secretory demand associated with feeding and microbial activity [11, 27]. Given the extensive biosynthetic and secretory machinery required for MUC2 production, coordinated temporal regulation of cholesterol synthesis may represent an additional mechanism through which the goblet-cell clock prepares the secretory apparatus for predictable changes in physiological demand

By generating a new conditional Muc2-Cre-*Bmal1* KO, we define the importance and specific contributions of the goblet intrinsic clocks to mucus barrier function and gut microbiota. Robust diurnal oscillations in composition and metabolic output of the gut microbiome have been shown, driven in part by feeding rhythms and the host circadian system [28, 29]. The mechanisms controlling the diurnal rhythms in intestinal microbiota are complex and multifactorial although recent work has shown that ablation of *Bmal1* in all intestinal epithelial cells disrupts the rhythmicity of the microbiota [11]. Our data using the conditional Muc2-*Bmal1* KO mouse shows that the molecular clock in the goblet cell is a major driver of diurnal changes in the diversity of the intestinal bacterial taxa, potentially through its regulation of the daily dynamics and biochemical composition of mucus.. Thus, our mouse model provides a unique opportunity to understand the contribution of goblet cell-intrinsic circadian rhythms to influencing the daily changes in the intestinal microbiota.

Our research has revealed a new role for circadian biology in the regulation of the mucus barrier. The knowledge generated here on the circadian control of mucus production and the effects on its biochemical and barrier properties, may have far reaching implications. For instance, Goblet cell-clock regulation of intestinal mucus may be a key aspect of the reported time-of-day dependent symptoms of inflammatory bowel disease (IBD) and the association of shift work with bowel disease [30-35]. This idea is supported by work in mice which showed that environmental or genetic disruption of circadian rhythms, either through shifting of light dark cycle, or mutation of the *Clock* gene, increases intestinal epithelial barrier permeability and promotes alcohol-induced gut leakiness and inflammation [36]. Additionally, understanding circadian regulation of the mucus barrier may provide new insight into the circadian responses to external challenges such as those involved in infection and immunity and may also suggest more effective time-of-day regimens for the delivery of therapeutic agents across mucus barriers.

Future work is warranted on how goblet cell clocks are regulated by signals from the intestinal environment. It is likely that goblet cells will integrate a range of rhythmic cues, including feeding rhythms and nutrient fluctuations (a known strong clock synchronizer of intestinal epithelial clocks), microbial oscillations, glucocorticoids and autonomic nervous system activity [8]. These timing signals will help align the activity of goblet cells, such as the synthesis, modification and secretion of mucus according to local physiological demands.

## Methods

### Mice

The Muc2iCre transgenic mouse line was generated by ‘bacterial artificial chromosome’ (BAC) transgenesis using a rat BAC containing the *Muc2* locus (CH230-244C22). The codon-optimized iCre recombinase sequence was inserted at the *Muc2* start codon, placing iCre expression under control of the *Muc2* regulatory elements. The Muc2iCre BAC fragment was introduced into C57BL/6J oocytes by pronuclear injection. Targeted Locus Amplification (TLA; Cergentis) identified integration of the transgene on mouse chromosome 3 (133,465,565– 133,468,815), with an estimated copy number of 2–11 copies. The generation and characterization of this mouse line are described in detail in Vanhercke et al. 2026 [12]. To generate cell-specific reporter mice, the Muc2iCre line was crossed with Rosa26floxSTOPfloxYFP mice, generating Ros26YFP-Muc2iCre (referred to as Muc2iCre:YFP) mice.

Male C57BL/6 mice aged 8-10 weeks were purchased from Envigo, U.K. Muc2iCre:YFP mice were provided by Professor L. Vereecke (VIB Center for Inflammation Research, and Ghent University, Ghent, Belgium) and 8 – 12-week-old male mice were used for time-series goblet cell harvesting. *Bmal1* flox/flox mice [37] were crossed onto the Muc2iCre-YFP background, creating a goblet cell-selective *Bmal1* KO mouse model. Male 8 – 10-week-old Bmal1KO and WT littermate control mice were used for all Bmal1 KO experiments. Mice were housed under specific pathogen–free conditions, with water and chow provided *ad libitum*, with constant temperature, and a 12-h light and dark cycle (6am; lights-on ZT0 (resting)), 6pm lights-off ZT12 (active)). All mice were euthanized using a rising concentration of CO_2_. All animal procedures were performed under the regulations of the Home Office Scientific Procedures Act (1986) and were subject to review by the University of Manchester Animal Welfare and Ethical Review Body (AWERB). The experiments conform to the ARRIVE guidelines.

### Immunohistochemistry

Freshly isolated distal colons were fixed in methacarn solution (60% absolute methanol, 30% chloroform, 10% acetic acid) for 24 h, washed in 100% methanol, and embedded in paraffin. Five-micrometre sections were stained with periodic acid–Schiff (PAS) reagent or processed for immunofluorescence using the following primary reagents: rabbit anti-Muc2 (raised against the synthetic peptide sequence CPEDRPIYDEDLKK), guinea pig anti-BMAL1 and anti-PER1 antibodies [38], and a panel of biotinylated lectins (WGA, UEA I, SNA, SBA, and RCA; Vector Laboratories). For combined fluorescence *in situ* hybridisation (FISH) and Muc2 immunostaining, dewaxed sections were incubated for 2 h at 46 °C with a Cy3-conjugated universal bacterial 16S rRNA probe (EUB338; 5′-GCTGCCTCCCGTAGGAGT-3′) diluted in hybridisation buffer (0.9 M NaCl, 20 mM Tris-HCl [pH 7.2], 0.01% SDS), washed, and subsequently stained with the rabbit anti-Muc2 primary antibody. Bound primary antibodies and lectins were detected using goat anti-rabbit IgG Alexa Fluor 488, goat anti-guinea pig IgG Alexa Fluor 546, and streptavidin–Alexa Fluor 546 (Invitrogen), respectively. Sections were counterstained with DAPI. Images were acquired using a Zeiss Axio Imager.D2 upright microscope equipped with a CoolSNAP HQ2 camera (Photometrics) controlled by MetaVue software and processed and analysed using Fiji/ImageJ (v1.54; http://imagej.net)

Formalin fixed, paraffin-embedded (FFPE) human colon tissue was stained for goblet cells with RCA lectin (red) and BMAL1 protein (green). Sections were counterstained with DAPI. FFPE samples used in this work have been collected by the MCRC biobank (HTA licence number: 30004) under the Research Tissue Biobank ethics, reference number 22/NW/0352.

### RNAScope staining

RNA *in situ* hybridization was performed on jejunum, caecum and distal colon tissues fixed and sectioned as described above using the RNAscope Multiplex Fluorescent Reagent Kit v2 (Biotechne) according to the manufacturer’s instructions. Briefly, sections were deparaffinized, treated with hydrogen peroxide, subjected to target retrieval and stained using the Co-Detection Ancillary Kit with either anti-EpCAM antibody (cat# ab71916, Abcam) or anti-Muc2 antibody. Sections were incubated with Protease Plus reagent and RNAscope probes targeting Muc2, *Per1*, and *Bmal1* (Bio-techne) were hybridized to target transcripts at 40°C in a HybEZ™ oven. Next, signal amplification followed by fluorophore development (Opal™ 570 or Opal™ 690, Akoya Biosciences) was performed and then stained with a goat anti-rabbit AlexaFluor 488 secondary antibody (cat#A-11008, Invitrogen), counterstained with DAPI, and mounted with ProLong™ Gold Antifade Mountant for image analysis. Images were captured using a Zeiss Axioimager.D2 upright microscope/Coolsnap HQ2 camera (Photometrics) through MetaVue Software. Images were processed and analyzed using Fiji/ImageJ (v1.54; http://imagej.net). For quantitative analysis, channels were split and the number of probe-positive cells was manually counted per intact crypt across at least 20 crypts per animal. For qualitative assessment of target co-expression, channels were merged into composite images to generate representative overlays showing probe colocalization, with brightness and contrast adjusted uniformly across all images.

### RT-PCR

Total RNA was extracted from mouse colon tissue using standard phenol–chloroform methods. Briefly, colon tissues were homogenized in TRIzol reagent using a bead mill and RNA was isolated according to the manufacturer’s protocol. For cDNA synthesis, 0.5–1 μg of total RNA was reverse transcribed using the LunaScript® RT SuperMix following the manufacturer’s instructions. cDNA was diluted to an appropriate working concentration for qPCR. Quantitative PCR (qPCR) was performed using Luna Universal qPCR Master Mix (1X) on a QuantStudio3 thermocycler (Thermo Fisher). Reactions (20 µL) contained 1–2 µL cDNA template, 0.5 µL each of forward and reverse primers, and qPCR master mix. All samples were run in technical triplicate. No-RT and no-template controls were included to check for genomic DNA contamination and primer-dimers. Relative gene expression was calculated using the ΔΔCt method and expression levels were normalized to the reference gene RPL13. Primer sequences were as follows; Muc2 Forward, 5’-ATG CCC ACC TCC TCA AAG AC-3’ and Reverse, 5’-GTA GTT TCC GTT GGA ACA GTG AA-3’; Rpl13 Forward, 5’-ACT GGT CTA GGA CCC GAG AAG-3’ and Reverse, 5’-CTC CCA CCT TGT CTC CAG TC-3’.

### Time-series goblet cell collection

For goblet cell isolation, freshly collected distal colon from Muc2-iCre:YFP mice (one mouse per sample) were flushed with ice-cold HBSS (without Mg^2+^/Ca^2+^ supplemented with HEPES, pH7.2) to remove luminal content. The tissue was opened longitudinally, rinsed and cut into 0.5 cm sections. Epithelial isolation was performed by incubating the tissue twice for 30 min in 20 mL pre-digestion buffer (HBSSwo, 5mM EDTA, 5% FCS and 1mM DTT) in a shaking incubator at 37°C and 140 RPM. The epithelium was detached by vortexing for 30 s and the remaining tissue was discarded. Isolated epithelial cells were centrifuged at 400 RCF for 10 min at 4°C and then washed and re-suspended in 1 mL ice-cold PBS. Cells were stained with Fixable Viability Dye for 30 min on ice and washed in ice-cold HBSS before re-suspension in 1 mL HBSS + 5 mM EDTA. Goblet cells were sorted using a BD ARIA (Becton Dickinson) according to the presence or absence of YFP signal (FIG. S3A). Samples from WT C57BL/6 mouse were used as negative control. Cells were sorted into cold HBSSwo buffer.

### RNA isolation

RNA from sorted goblet cells was isolated and purified using a ReliaPrep™ RNA Cell Miniprep System (Promega) as per manufacturers protocol. In brief, sorted goblet cells were washed in ice-cold sterile HBSS, supernatant removed and frozen at -80°C for later use. Frozen cell pellets were resuspended in BL + TG Buffer (Promega) with Isopropanol and resuspended. Cell lysates were added onto ReliaPrep™ RNA Cell Miniprep Systemcolumns and columns were processed according to manufacturer’s instructions and the RNA was eluted in nuclease-free water and concentration measured using a NanoDrop 2000 (Thermo Fisher Scientific). The quality of all resuspended mRNA was measured using a QubitTM Fluorometer (Thermo Fisher Scientific) and RNA integrity measured using a 2200 TapeStation (Agilent Technologies) to ensure good quality for downstream analysis.

### RNA sequencing

RNA was checked for quality and prepared for sequencing in the Genomic Technologies Core Facility in Manchester. Unmapped paired-end sequences from an Illumina HiSeq4000 sequencer were tested by FastQC (Babraham bioinformatics). Sequence adaptors were removed, and reads were quality trimmed using Trimmomatic_0.39 S6. The reads were mapped against the reference genome (mm10/GRCm38) and counts per gene were calculated using annotation from GENCODE M25 (http://www.gencodegenes.org/) using STAR_2.7.7a S7.

### Analysis of temporal RNAseq data

Resulting counts table was filtered for low expression genes using mean ≥ 50 reads across all timepoints and replicates per gene. RNA-seq counts were normalized using DESeq2 (v1.28.1) and rhythmic genes were identified using the RAIN algorithm, a non-parametric method for detecting waveform patterns in biological datasets [39]. The rhythmic genes with a 24-hour period and Benjamini-Hochberg adjusted p-value (BH.Q) ≤ 0.05 were selected for further study. These genes were clustered with R function kmeans. Principal components analysis was carried out in R (v4.1.2) and heatmaps generated using the pheatmap package (v1.0.12) with Rose plots and gene expression profiles generated using ggplot2 (v3.3.6). Gene ontology enrichment of each cluster was studied using clusterProfiler and Enrichr v3.1 and enriched GO terms of interest with a significance threshold of adjusted P < 0.1 were selected.

### Microbiome Analysis

Transnetyx Microbiome kits containing barcoded sample collection tubes were provided by Transnetyx (Cordova, TN, USA). Mouse faecal samples (2 pellets per mouse andn=4 samples per group) were collected into barcoded tubes containing DNA stabilization buffer and shipped to Transnetyx (Cordova, TN, USA) for shallow whole-genome shotgun sequencing. Genomic DNA was extracted using the DNeasy 96 PowerSoil Pro QIAcube HT kit (Qiagen), and sequencing libraries were prepared using the KAPA HyperPlus protocol (Roche) with unique dual-indexed adapters. Libraries were sequenced on an Illumina NextSeq 2000 platform at a target depth of 2 million 2 × 150 bp paired-end reads per sample. Raw FASTQ files were uploaded to the One Codex bioinformatics platform for taxonomic classification against the One Codex reference database (consisting of >148K whole microbial reference genomes) via exact *k*-mer alignment (*k* = 31). Based on the relative frequency of unique k-mers in the sample, sequencing artifacts are filtered out of the sample. Following automated artifact filtering, taxonomic relative abundances were estimated from sequencing depth and genome coverage. Downstream community composition and statistical analyses were performed using BiotaBase (Transnetyx) to evaluate alpha diversity (observed taxa), beta diversity via principal component analysis (PCA), and genus-level relative abundances.

### Statistical analysis

Prism (GraphPad Software) was used to perform histological statistical analyses. Difference between groups was calculated using either a One-way or Two-way ANOVA followed by Sidak’s post-hoc test for multiple comparisons (the test for each graph is specified in the figure legend). Graphs were annotated with the following markers to denote significance: *, p ≤ 0.05; **, p ≤ 0.01; ***, p ≤ 0.001; ****P ≤ 0.0001. All graphs show mean ± SEM. All experimental data were verified in at least 2 independent experiments.

## Acknowledgements

We thank the University of Manchester Biological Services, Genomic Technologies, and Histology Core Facilities for their technical support.

## Figure Legends

**Supplementary Figure S1.**
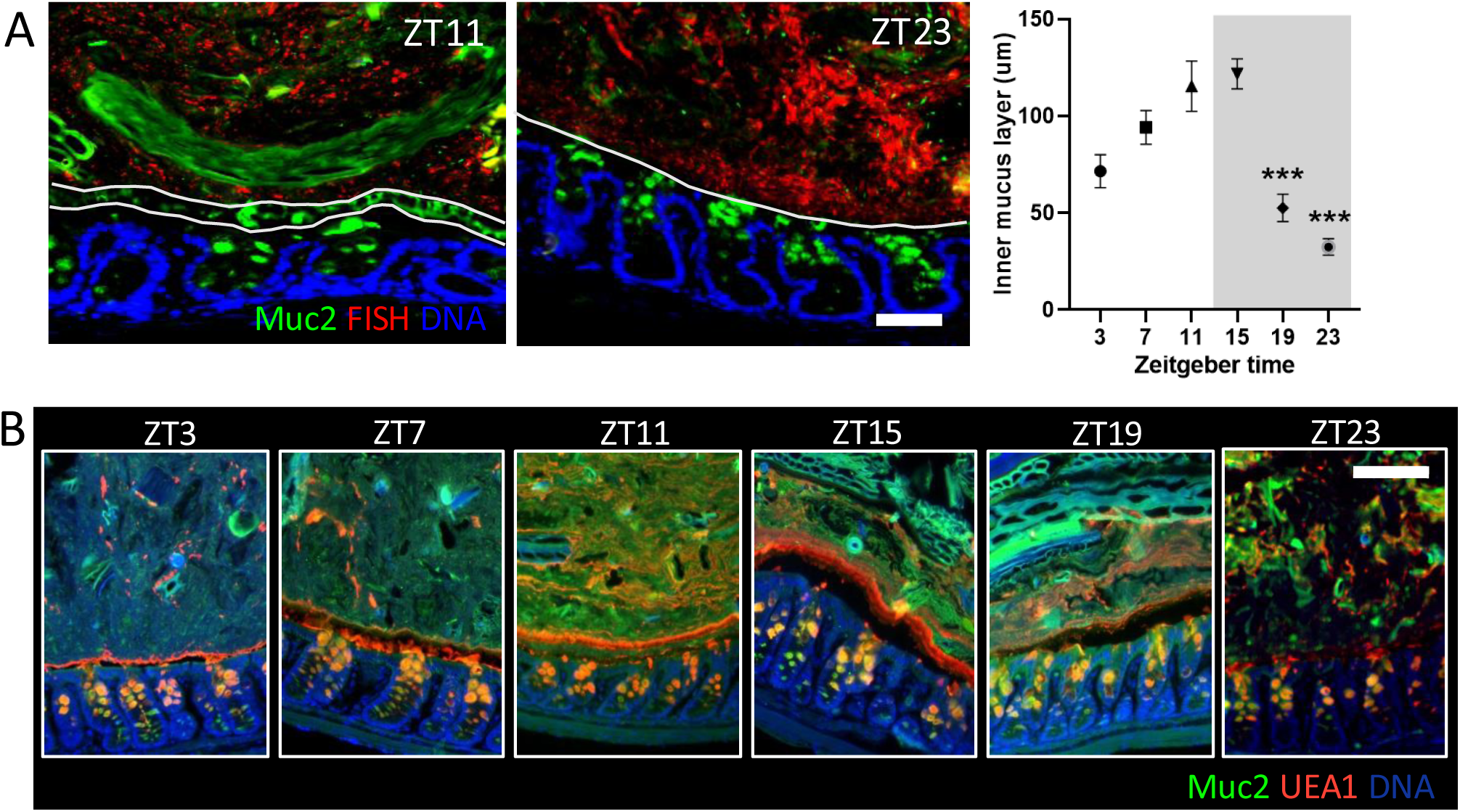
Colon inner mucus layer and bacterial localisation vary between day and night. (A) Representative images of anti-Muc2 glycoprotein (green) and bacterial 16S FISH (red) staining from ZT11 and ZT23 colon sections. Quantification of the inner mucus layer thickness (white lines) from colon sections over 24 h (bar, 50µm). (B) Representative images from colon sections stained with anti-Muc2 glycoprotein antibody (green) and UEA1 (fucose-binding lectin -red) (bar, 50µm). Error bars indicate the mean ± SEM. Comparisons between groups were calculated using a one-way ANOVA. ***P ≤ 0.001. (ZT = zeitgeber time, ZT0 = lights-on; ZT12 = lights-off).

**Supplementary Figure S2.**
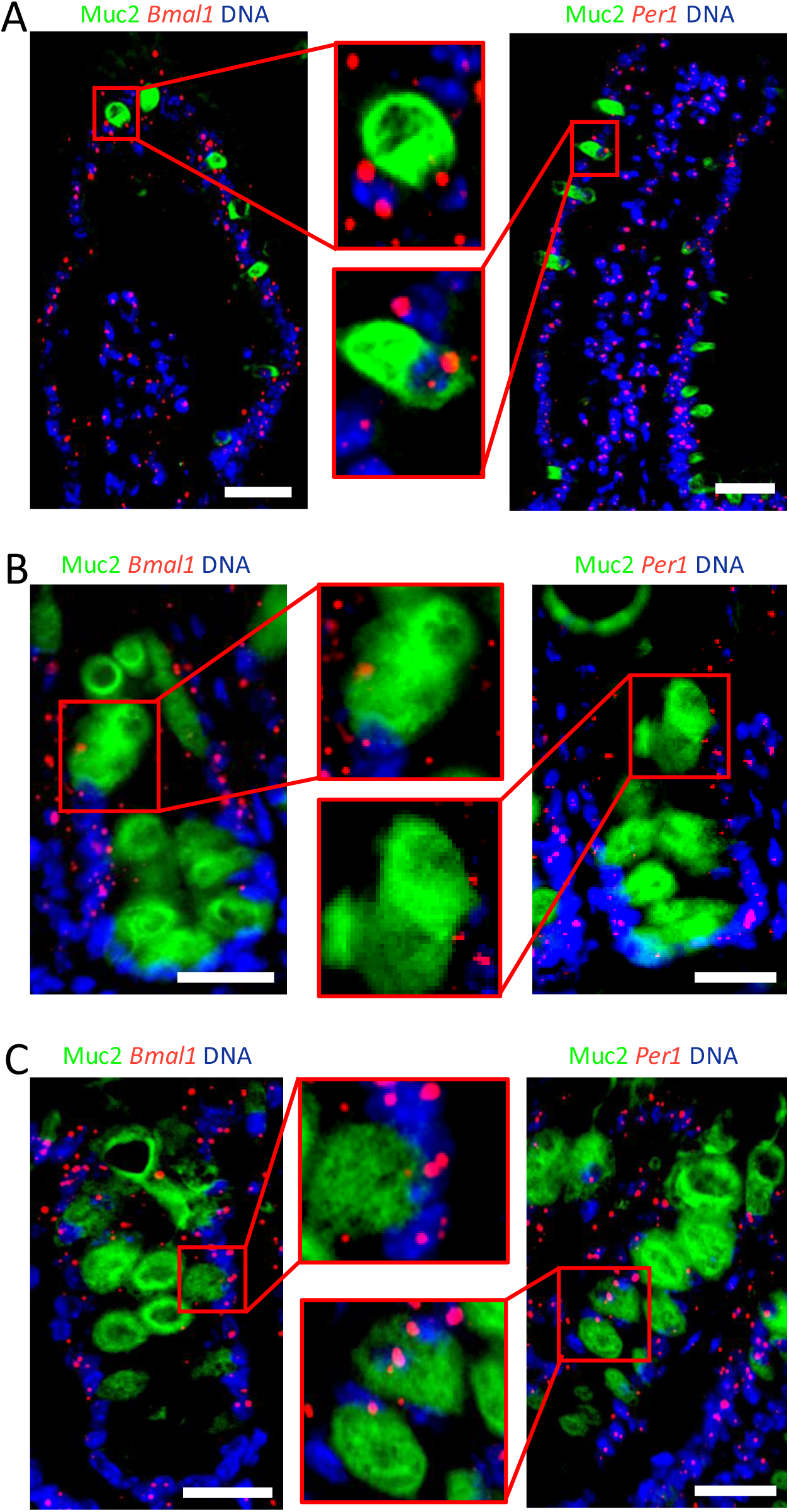
Goblet cells express molecular clock genes throughout the intestine. Jejunum tissue (A), caecum tissue (B) and distal colon tissue (C) were collected from C57BL/6 mice and co-stained for of Muc2 glycoprotein (green) and circadian clock transcripts *Bmal1* (red – left panel) and *Per1* (red – right panel). Images demonstrate secretory granule staining of Muc2 and nuclear expression of clock gene transcripts within the same cell, in each region of the intestine (bar, 25µm).

**Supplementary Figure S3.**
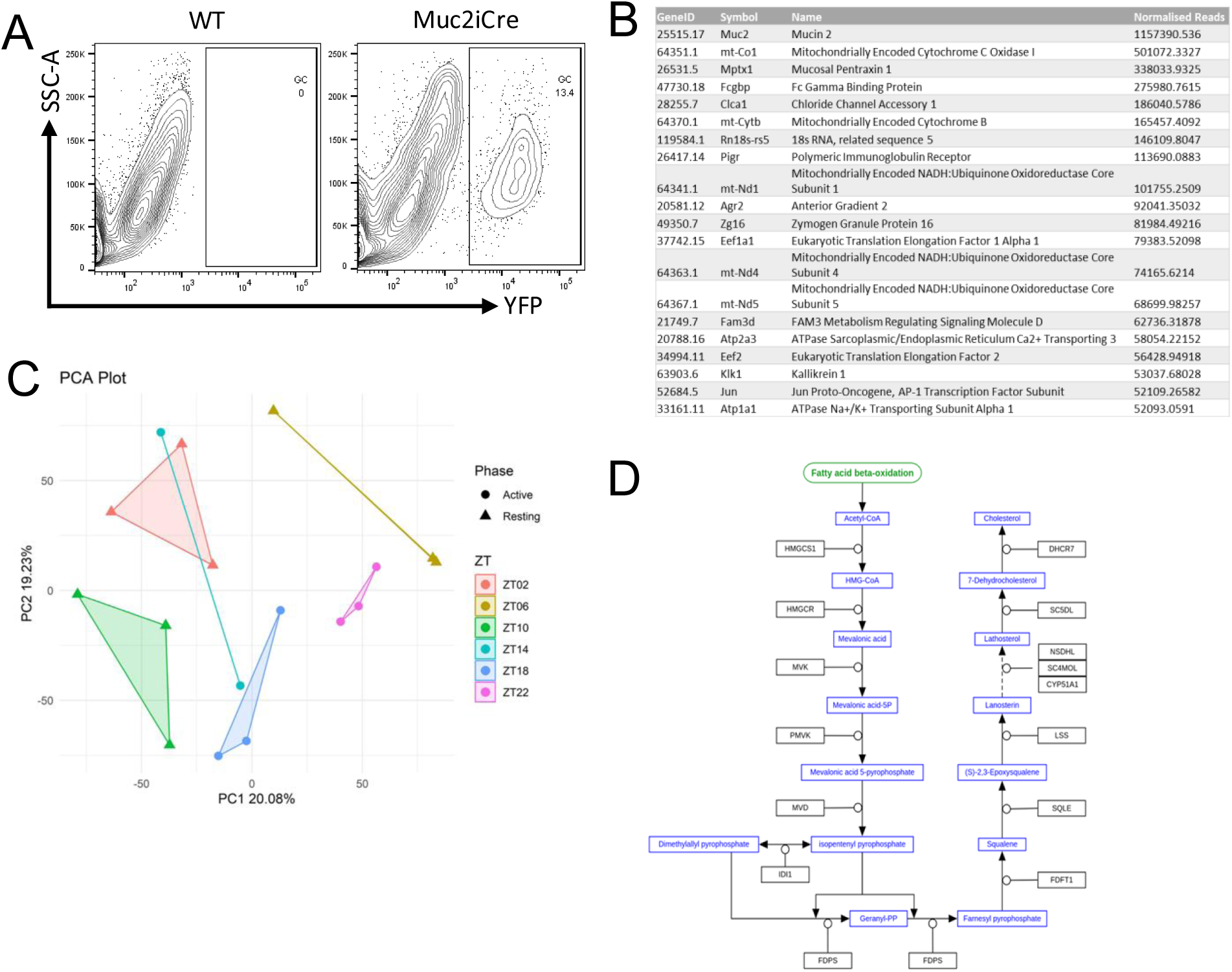
Validation of goblet cell isolation and transcriptional profiling. (A) Representative FACs plots showing isolation of YFP-positive goblet cells from the colons of Muc2-Cre mice compared with wild-type controls. (B) Top 20 most highly expressed genes identified in sorted goblet cells, confirming enrichment of goblet cell-associated transcripts including *Muc2* and associated secretory genes. (C) PCA of global gene expression (total genes 56923) demonstrates clustering of samples by zeitgeber time, indicating temporal variation in goblet cell transcriptome. (D) Schematic representation of the cholesterol biosynthesis pathway highlighting key enzymatic steps (black boxes) identified in the rhythmic transcriptome.

**Supplementary Figure S4.**
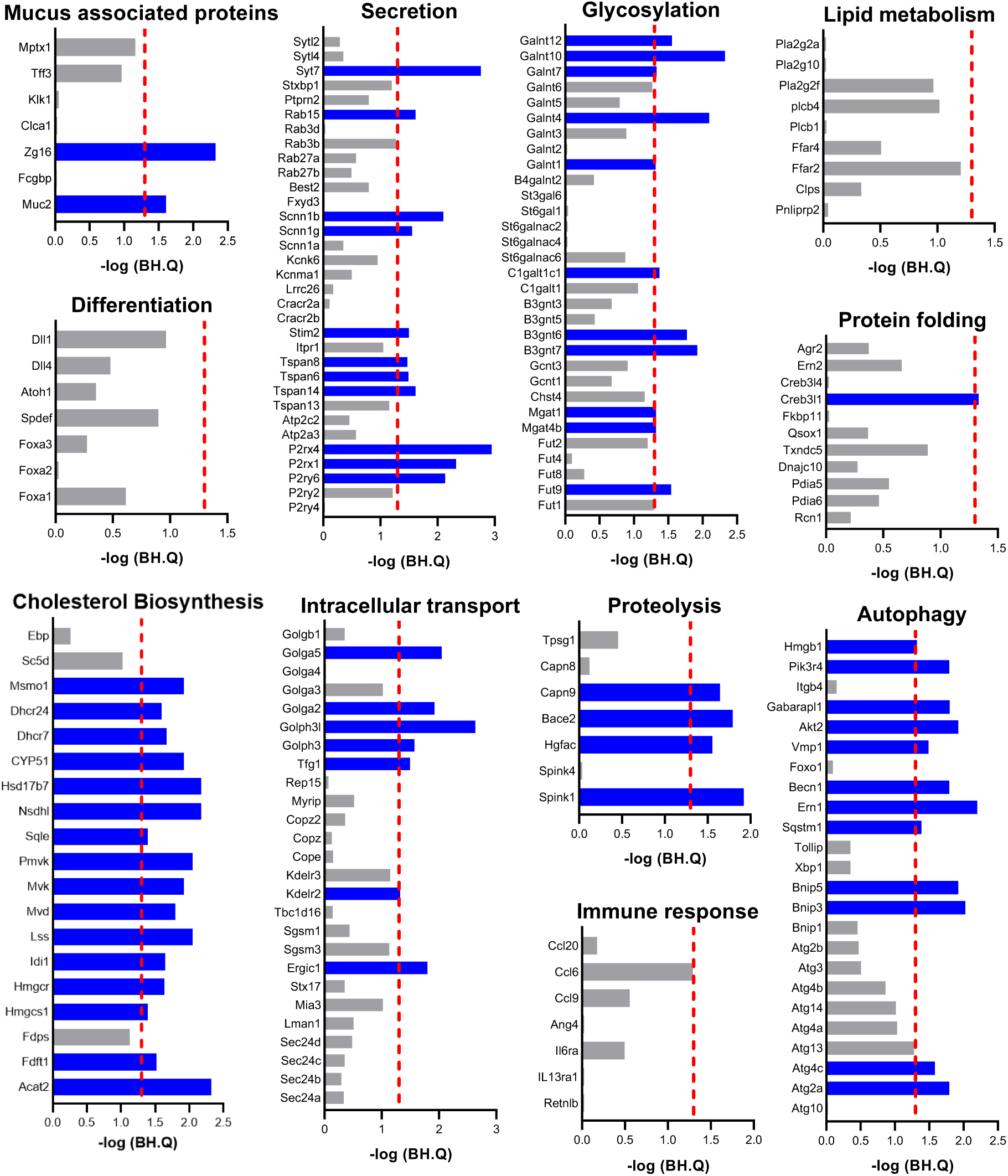
Pathway-specific distribution of rhythmic and non-rhythmic genes in colonic goblet cells. Annotated gene sets representing key goblet cell pathways, including mucus-associated proteins, secretion, glycosylation, lipid metabolism, differentiation, protein folding, cholesterol biosynthesis, intracellular transport, proteolysis, immune response, and autophagy, are displayed with rhythmic genes indicated in blue and non-rhythmic genes in grey. Gene level rhythmic significance was determined using RAIN – expressed as -log (BH.Q<0.05), with the dashed red line indicating the threshold for statistical significance. Pathway-level analysis reveals that circadian regulation is not uniformly distributed across goblet cell functions, with strong enrichment of rhythmic genes observed in pathways related to secretion, cholesterol biosynthesis, glycosylation, and autophagy, whereas other pathways exhibit predominantly non-rhythmic gene expression.

**Supplementary Figure S5.**
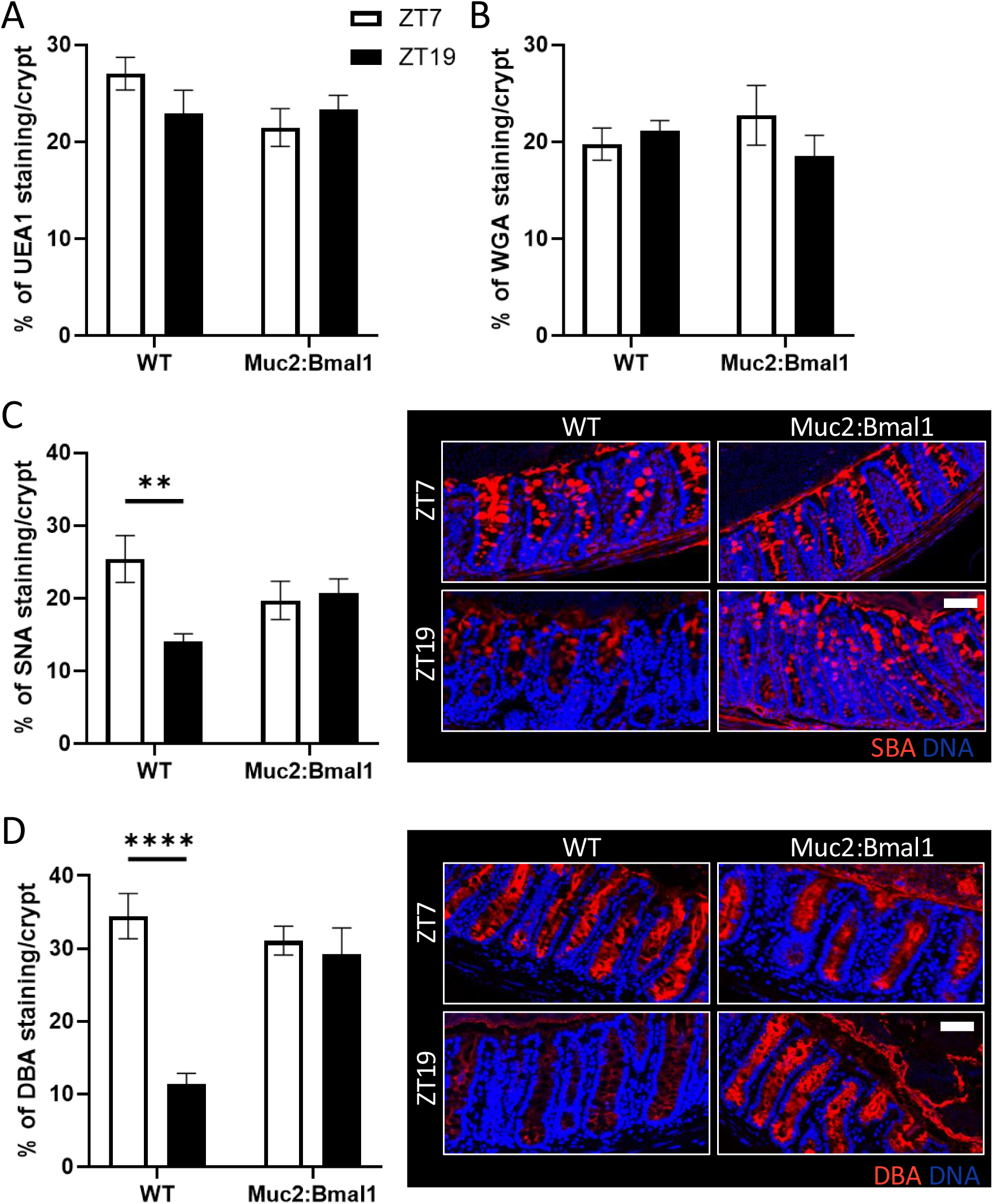
Altered glycosylation patterns in colonic goblet cells following goblet cell–specific deletion of *Bmal1*. Distal colon sections were collected from WT and Muc2-Bmal1 KO mice at ZT7 and ZT19 and methacarn fixed sections were stained with a panel of lectins. Colon sections were stained for lectins (A) UEA1; Fucose, (B) WGA; GlcNAc, (C) SNA; Neu5Ac and (D) DBA; GalNAc (bar, 50µm). The percentage number of lectin positive cells/crypt was determined from distal colon sections (n = 5 mice/group). Error bars indicate the mean ± SEM. Comparisons between groups were calculated using a two-way ANOVA. *, p ≤ 0.05; **, p ≤ 0.01; (ZT=zeitgeber time, ZT0=lights-on; ZT12=lights-off).

